# High Polyhyroxybutyrate Accumulation from Lignin-Containing Substrates by Engineered Bacteria Under Nitrate-Reducing Conditions

**DOI:** 10.64898/2026.12.19.775508

**Authors:** Dawn E. Holmes, Char Dorchak, Peter Tsi, LiHan Chan, Kristen M. DeAngelis

## Abstract

Lignin is a major component of lignocellulosic biomass that is underutilized, particularly under anaerobic conditions. Conversion of lignin-containing waste streams into value-added products such as polyhydroxybutyrate (PHB) can improve the sustainability of lignocellulosic biorefineries. In this study, we investigated the ability of three genetically engineered lignin degrading strains (*Enterobacter* SCF1, *Klebsiella* BRL6-2, and *Tolumonas* BRL6-1) to couple the degradation of lignin-containing substrates with PHB production. These strains were engineered to express the *phaCAB* operon from *Cupriavidus necator*. Two expression plasmids were evaluated: pC1k, containing a constitutive promoter, and pS85, containing an arabinose-inducible promoter. Two ionic liquid-pretreated sorghum fractions, soluble IL hydrolysate and lignin-enriched Lignol lignin (LL), were provided as substrates for growth and cultures were examined for PHB production under aerobic, nitrate-reducing, and fermentative conditions. All strains grew best under aerobic conditions, followed by nitrate-reducing and then fermentative conditions. Greater growth and PHB accumulation was observed with IL hydrolysate compared to LL and strains containing pS85 accumulated more PHB than those containing pC1k. During nitrate-reducing growth with IL hydrolysate, pS85-containing *Enterobacter*, *Tolumonas*, and *Klebsiella* accumulated PHB corresponding to 64.6%, 55.2%, nd 46.3% of cell dry weight, levels approaching those obtained under aerobic conditions. Nitrite and ammonium accumulated during nitrate reducing growth by all three strains. Genome-based metabolic models were constructed, and predictions of maximum PHB content were in close agreement with experimental results, with 77.8% of predictions falling within one standard deviation of the experimental means. The models predicted that increasing oxygen uptake capacity substantially improved PHB accumulation in the absence of nitrate but had relatively little effect when nitrate was present, suggesting that the availability of an external electron acceptor is important for PHB production. The high PHB contents obtained during nitrate-reducing growth suggest that these strains could be used to convert lignin-containing waste streams into bioplastics without the need for aeration.

## Introduction

Lignin is one of the most difficult components of lignocellulosic biomass to utilize and often remains in residual streams generated during biofuel production and anaerobic digestion (Ragauskas et al. 2014; Usman Khan and Kiaer Ahring 2020). Its resistance to biodegradation arises from its complex structure, which consists of aromatic units connected by a variety of ether and carbon-carbon bonds ((Martínez et al. 2005; Ragauskas et al. 2014). Aerobic lignin degradation has been studied extensively in white-rot fungi and certain bacteria, including *Rhodococcus* and *Streptomyces* species (Martínez et al. 2005; Ahmad et al. 2011; Tan et al. 2022; Gottschalk et al. 2008). These organisms produce peroxidases and laccases that oxidize lignin and cleave bonds between aromatic units (Bugg 2024; Pollegioni et al. 2015; Martínez et al. 2005). Much less is known about how microorganisms degrade lignin under anaerobic conditions. Although several anaerobic bacteria can transform lignin or metabolize lignin-derived aromatic compounds (Taylor 1983; Wang et al. 2013; Fuchs et al. 2011; Mechichi et al. 2005; Jing Duan et al. 2016; J. Duan et al. 2016), the enzymes responsible for the initial depolymerization of intact lignin have not been well characterized. Anaerobic aromatic metabolism can involve O-demethylation, reductive dearomatization, and hydrolytic ring cleavage, rather than the oxygen-dependent reactions used in aerobic aromatic degradation (Fuchs et al. 2011; Carmona et al. 2009).

Several bacteria have been isolated under anaerobic conditions using alkali or kraft lignin in the isolation medium, including *Acetoanaerobium* sp. WJDL-Y2, *Dysgonomonas* sp. WJDL-Y1, *Enterobacter lignolyticus* SCF1, *Tolumonas lignolytica* BRL6-1, and *Klebsiella oxytoca* BRL6-2 (Deangelis et al. 2013, 2011; Jing Duan et al. 2016; J. Duan et al. 2016; Billings et al. 2015; Chaput et al. 2020; Woo et al. 2014). Genomic studies of the latter three strains identified several genes potentially involved in lignin transformation and aromatic compound metabolism, including peroxidases and enzymes associated with aromatic compound degradation (Deangelis et al. 2011; Billings et al. 2015; Woo et al. 2014; Orellana et al. 2017). *Enterobacter* SCF1 and *Klebsiella* BRL6-2 also tolerate elevated concentrations of ionic liquids, making them potentially useful for processing pretreated lignocellulosic biomass (Khudyakov et al. 2012; Woo et al. 2014). Although these strains were originally isolated using lignin as the sole added carbon source, subsequent examinination of lignin associated growth and metabolism in these strains used additional carbon sources, such as xylose or glucose (Deangelis et al. 2013; Billings et al. 2015; Chaput et al. 2020).

Pretreatment of lignocellulosic biomass can make lignin-associated carbon more accessible to microorganisms and reduce the need for supplemental carbon sources. Ionic liquid (IL) pretreatment uses salts that are liquid under the processing conditions to disrupt the structure of lignocellulosic biomass, making components that are more readily degraded by microorganisms easier to access (Brandt et al. 2013; Singh et al. 2009). After pretreatment and subsequent fractionation steps, this process can generate several lignin-containing streams, including IL hydrolysate and Lignol lignin (LL) (Supplementary Figure S1). IL hydrolysate contains soluble organic compounds, including sugars and lignin derived aromatic compounds. LL is less soluble and may be more difficult for microorganisms to utilize. Previous studies have demonstrated that IL-pretreated biomass can support microbial fermentation and improve biogas production during anaerobic digestion (Gao et al. 2013; Sundstrom et al. 2018).

Converting lignin-containing waste streams into value-added products could improve the economic viability of lignocellulosic biorefineries. One promising approach is the production of polyhydroxyalkanoates (PHAs), a family of biodegradable polyesters that microorganisms accumulate as intracellular carbon and energy reserves (Sabapathy et al. 2020). Poly(3-hydroxybutyrate) (PHB), one of the best characterized PHAs, has attracted interest as an alternative to petroleum-derived plastics (Meereboer et al. 2020). Several studies have demonstrated PHA production from lignin-derived aromatic compounds and lignin-containing streams. For example, *Pseudomonas putida* has been used to produce PHAs from lignin derived aromatic compounds and lignin enriched substrates (Linger et al. 2014; Salvachúa et al. 2020; Xu et al. 2021). However, most of these studies have focused on aerobic PHA production and considerably less is known about PHA accumulation from lignin-containing substrates under anaerobic conditions.

PHB biosynthesis has been extensively studied in *Cupriavidus necator*, which contains three genes encoding enzymes needed to convert acetyl-CoA into PHB: β-ketothiolase (PhaA), NADPH-dependent acetoacetyl-CoA reductase (PhaB), and PHB synthase (PhaC) (Peoples and Sinskey 1989b, 1989a; Hectors et al. 2025; Zhang et al. 2022). Introducing these genes into other bacteria can enable PHB production or increase PHB accumulation (Możejko-Ciesielska and Kiewisz 2016). Previous studies have demonstrated PHB accumulation under fermentative conditions in engineered *Escherichia coli* (Carlson et al. 2005) and during nitrate-reducing growth by *Aromatoleum aromaticum*, *Azoarcus* sp. CIB, and *Paracoccus denitrificans* (Trautwein et al. 2012; Barak and van Rijn 2000; Zamarro et al. 2017). *Pseudomonas stutzeri* P156 was also able to produce PHAs while growing anaerobically with lignosulfonate (Wang et al. 2013). These studies clearly have shown that PHB can accumulate without oxygen, but the effects of different anaerobic growth conditions on PHB production in lignin-degrading bacteria remain poorly understood.

In this study, we investigated the potential for PHB production from lignin-containing substrates using three facultatively anaerobic bacterial strains previously associated with lignin utilization; *E. lignolyticus* SCF1, *K. oxytoca* BRL6-2, and *T. lignolytica* BRL6-1. We first evaluated their growth with IL hydrolysate and LL under aerobic, fermentative, and nitrate-reducing conditions. We then introduced two plasmids carrying the *C. necator phaCAB* operon, one with an arabinose-inducible promoter (pS85) and the other with a constitutive promoter (pC1k) (Li et al. 2025). Both plasmids had previously been used to produce PHB in *P. putida* under aerobic conditions (Li et al. 2025). We examined how bacterial host, expression system, lignin preparation, and growth condition affected PHB accumulation. We also used statistical and genome-scale metabolic modeling to identify the factors most strongly associated with PHB production and predict conditions that favor PHB accumulation. These experiments provide a basis for developing facultatively anaerobic bacteria capable of producing PHB from lignin containing waste streams, potentially expanding the options for converting lignin-rich wastes into useful products.

**Supplementary Figure S1.**
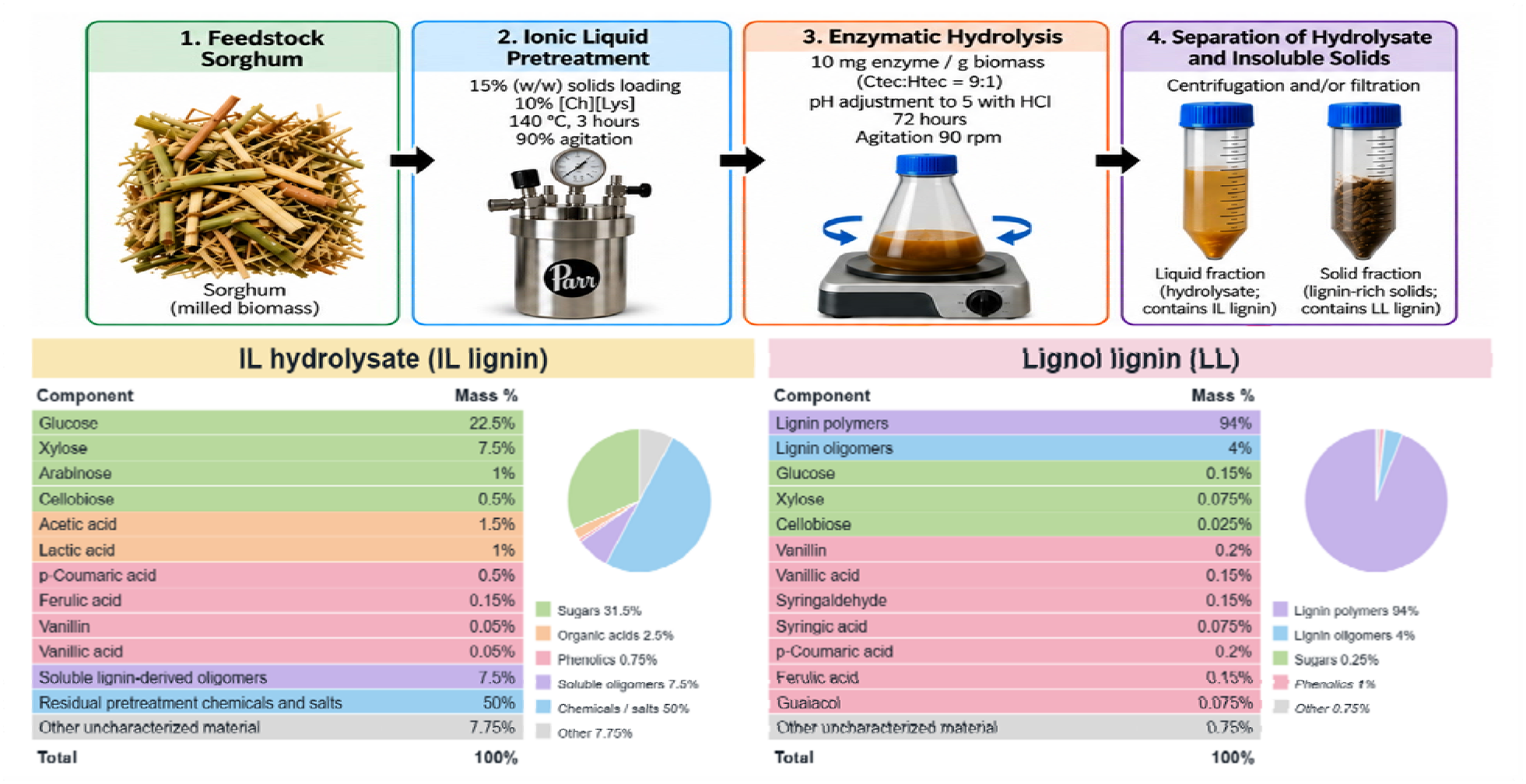
Preparation and hypothetical composition of ionic liquid (IL) hydrolysate and Lignol lignin (LL) derived from sorghum. Schematic illustrating how sorghum was subjected to ionic liquid pretreatment, enzymatically hydrolyzed, and then separated into soluble (IL) and insoluble (LL) fractions. The tables and pie charts show the predicted chemical compositions of both fractions. Cultures were grown with 0.5 g/L IL and LL as substrates in minimal medium.

## Materials and Methods

### Bacterial strains, plasmids, and culture conditions

*E. lignolyticus* SCF1 (DSM 25997) (Deangelis et al. 2013), *K. oxytoca* BRL6-2 (DSM 25465) (Woo et al. 2014), and *T. lignolytica* BRL6-1 (DSM 100457) (Billings et al. 2015) were obtained from our laboratory culture collection. Each strain was transformed with one of two plasmids carrying the *C. necator phaCAB* operon, which encodes β-ketothiolase (PhaA), acetoacetyl-CoA reductase (PhaB), and PHB synthase (PhaC). The plasmids, PphaC1k-phaCAB (hereafter pC1k) and ParaB-phaCAB (hereafter pS85) were kindly provided by Dr. Kang Lan Tee (Li et al. 2025). The pC1k plasmid constitutively expresses *phaCAB* under the control of the PphaC1 promoter derived from *C. necator* (Johnson et al. 2018). The pS85 plasmid was derived from pPS85 (Calero et al. 2016) and expresses *phaCAB* under the control of the arabinose-inducible pBAD promoter (Li et al. 2025). Kanamycin (50 µg/ml) and gentamycin (10 µg/ml) were used to select for strains containing pC1k and pS85, respectively. Expression of *phaCAB* from pS85 was induced by adding 0.1% (w/v) arabinose to the growth medium.

### Growth media and substrates

Cultures were grown in modified Brunner mineral medium (DSMZ medium 457; DSMZ,2012), in which the concentration of (NH_4_)_2_SO_4_ was reduced from 0.5 to 0.2 g/L. The medium was supplemented with 5 ml/L of a vitamin stock solution containing (per liter): biotin, 20 mg; folic acid, 20 mg; thiamine-HCl, 50 mg; riboflavin, 50 mg; nicotinic acid, 50 mg; calcium D-pantothenate, 50 mg; vitamin B12, 1 mg; p-aminobenzoic acid, 50 mg; and lipoic acid, 50 mg.

Ionic liquid (IL) hydrolysate and Lignol lignin (LL) were supplied at a concentration of 0.5 g/L. Lignin concentrations were estimated using a Folin-Ciocalteu assay (Singleton et al. 1999), with a standard curve prepared from known concentrations of alkaline lignin dissolved in NaOH. Based on this assay, the final concentations of lignin in both IL hydrolysate and LL were ∼0.5 g/L.

For cultures containing pS85, 0.1% (w/v) arabinose was added to induce expression of the *phaCAB* operon. Lignin-free controls were included as described in the figure legends. All cultures were incubated at 30°C in the dark. Aerobic cultures were grown in 25-ml tubes with shaking at 180 rpm. Anaerobic cultures were grown in 25-ml Balch tubes sealed with butyl rubber stoppers and aluminum crimp caps. Oxygen was removed by flushing the tubes with N_2_ gas, and anaerobic cultures were incubated without shaking. All cultures contained 10 ml of medium. For anaerobic nitrate reducing conditions, NaNO_3_ was added to a final concentration of 15 mM. Anaerobic fermentative cultures were grown without the added nitrate.

### Preparation of lignin-containing substrates

Ionic liquid (IL) hydrolysate and Lignol lignin (LL) were provided by the Joint BioEnergy Institute (JBEI). The IL hydrolysate was prepared from wild-type sorghum biomass pretreated with 10% (w/w) cholinium lysinate ([Ch][Lys]) at 15% (w/w) solids loading and 140°C for 3 hours (Supplementary Figure S1). Following pretreatment, the pH was adjusted to 5 with HCl, and enzymatic hydrolysis was performed for 72 hours at 90 rpm using a mixture of Cellic Ctec and Htec enzymes (9:1 ratio) at a total loading of 10 mg enzyme/g biomass. The resulting material was concentrated by tangential flow filtration (TFF), and the retentate was provided as a liquid for use in this study. LL was supplied as a dry powder and solubolized in 0.5 M NaOH before use. LL (5 g) was added to 80 ml of 0.5 M NaOH and stirred at 60°C until dissolved. After cooling to room temperature, the volume was adjusted to 100 ml with 0.5 M NaOH.

### Preparation of electrocompetent cells and transformation

Cells were grown in 500 mL of SOB medium to an OD_600_ of 0.4–0.5. Cultures were chilled on ice and harvested by centrifugation at 4,000 rpm for 10 min at 4 °C. Cells were washed three times with ice-cold, sterile 10% (v/v) glycerol using approximately 1, 0.5, and 0.1 times the original culture volume, respectively, with centrifugation between washes. The final cell pellet was resuspended in 0.5 mL of 10% glycerol, divided into 100-µL aliquots, and stored at −80 °C until use.

Plasmids were introduced by electroporation using a Bio-Rad Micropulser. Purified plasmid DNA (1 µg in 3 µl) was mixed with 100 µl of electrocompetent cells and transferred to a 0.2-cm gap electroporation cuvette. Cells were electroporated at 2.5 kV using an exponential-decay pulse. Immediately following electroporation, SOC recovery medium was added, and cells were incubated at 37°C for 1 hour before plating on LB agar containing either kanamycin (50 µg/ml) for pC1k or gentamycin (10 µg/ml) for pS85. Agar plates were then incubated overnight at 37°C.

### Growth measurements

Cell abundance was determined by direct microscopic counting of glutaraldehyde-fixed, DAPI-stained samples collected throughout cultivation, using a protocol modified from Kepner and Pratt (Kepner and Pratt 1994). Samples (1 mL) were fixed with glutaraldehyde at a final concentration of 1% (w/v). Fixed samples were stained with DAPI at a final concentration of 0.1 µg/mL for 7 min in the dark and filtered through 0.2-µm membrane filters (Millipore GTBP). Filters were rinsed with sterile diluent and mounted on microscope slides using an antifade mounting medium containing 4% *n*-propyl gallate in glycerol and phosphate-buffered saline (9:1). DAPI-stained cells were examined at 1000X magnification using a Zeiss Axioskop epifluorescence microscope equipped with an X-Cite 120LEDmini illumination system and a blue fluorescence filter set. Images were captured using an AxioCam 305 mono camera and ZEN imaging software.

Five randomly selected fields were imaged per sample, and cells were counted using CellProfiler 4.2.8 image analysis software (Broad Institute). Cell concentrations (cells/mL) were calculated from the number of cells counted, the effective filtration area, the area of each microscopic field, the sample volume filtered, and the dilution factor. Maximum cell abundance and specific growth rate were determined separately for each biological replicate. Specific growth rates (µ, h□¹) were calculated from the slope of the linear regression of the natural logarithm of cell abundance (cells/mL) against time during exponential growth. Values are reported as means ± standard deviations from three biological replicates.

### Nitrite and ammonium measurements

Nitrite and ammonium concentrations were measured in samples collected throughout growth from nitrate-amended cultures. Nitrite was measured using the Griess colorimetric assay (Green et al. 1982). For this assay, 100 µL of sample was mixed with 50 µL each of Griess reagents 1 and 2. Griess reagent 1 contained 0.1% (w/v) N-(1-naphthyl)ethylenediamine dihydrochloride and Griess reagent 2 contained 2% (w/v) sulfanilamide in 5% (v/v) phosphoric acid. Samples were incubated at room temperature in the dark for 30 minutes and absorbance was measured at 540 nm. Nitrite concentrations were calculated from a standard curve prepared with potassium nitrite (KNO_2_).

Ammonium concentrations were determined using a modified Berthelot colorimetric assay with 2-polyphenol and sodium nitroprusside (Rhine et al. 1998). The 2-phenylphenol-nitroprusside reagent contained 3.22% (w/v) 2-phenylphenol, 0.015% (w/v) sodium nitroprusside, and 0.75% (w/v) NaOH. The citrate reagent contained 0.17 trisodium citrate (pH 7.0), and the buffered hypochlorite reagent contained 1% (w/v) trisodium phosphate and 10% (v/v) sodium hypochlorite stock solution (10-15% available chlorine), adjusted to pH 13. For each measurement, 50 µl of sample or standard was mixed with 50 µl of citrate reagent and allowed to react for 1 minute. Then, 50 µl of 2-phenylphenol-nitroprusside reagent, 25 µl buffered hypochlorite reagent, and 100 µl of deionized water were added. Plates were mixed and incubated in the dark at room temperature before measuring absorbance at 660 nm. Ammonium concentrations were calculated from a standard curve prepared with ammonium sulfate [(NH_4_)_2_SO_4_].

### Fluorescence microscopy of PHB granules

Intracellular PHB granules were visualized by fluorescence microscopy following Nile Red staining using a protocol modied from Vidal-Mas et al (Vidal-Mas et al. 2001). Culture (1 ml) was centrifuged at 10,000 rpm for 2 minutes, and the cell pellet was washed twice with 0.9% (w/v) NaCl. Cells were resuspended in 250 µl of 70% (v/v) ethanol and stained with Nile Red prepared in dimethyl sulfoxide (DMSO) at a final concentration of 0.04 mg/ml. Samples were incubated in the dark for 15 minutes, centrifuged, washed twice with 0.9% NaCl, and resuspended in 100 µl of phosphate buffered saline (PBS).

For microscopy, coverslips were treated with 50 µl of 1% poly-L-lysine for 5 minutes to promote cell attachment. The treated coverslips were then placed in contact with 50 µl of the stained cell suspension for 5 minutes. Coverslips were mounted onto glass slides using 20 µl of antifade mounting medium, with the cell-coated surface facing the slide. Nile red stained cells were examined using a Zeiss Axioskop epifluorescence microscope equipped with an X-Cite 120LEDmini illumination system and a red fluorescence filter set. Images were acquired using an oil immersion objective. Representative images shown in Figure 3 were obtained from pS85-containing cultures grown aerobically with IL hydrolysate and 0.1% (w/v) arabinose.

### PHB extraction with the crotonic acid assay

PHB concentrations were determined using a modified crotonic acid assay (Law and Slepecky 1961). Cell pellets were dried out at 65°C and weighed to determine the cell dry weight (CDW). The dried pellets were resuspended in 300 µl of sodium hypochlorite and incubated at 50°C for 1 hour to digest non-PHB cellular material. Samples were then centrifuged at 13,000 rpm for 10 minutes, and the resulting pellets were washed sequentially with water, acetone, and ethanol, with centrifugation between washes. Following washing, PHB was dissolved in chloroform and converted to crotonic acid by heating with concentrated sulfuric acid at 100°C for 10 minutes. Absorbance was measured at 235 nm, and PHB concentrations were calculated using a standard curve prepared from purified PHB (Sigma-Aldrich) subjected to the same sulfuric acid treatment. PHB content was expressed as a percentage of CDW calculated as 100 × (mass of PHB / mass of dried biomass).

### Time-course Nile Red fluorescence assay

During cultivation, 250 µL of culture was sampled and mixed with 10 µL of Nile Red stock solution (0.1 mg/ml). Samples were incubated in the dark for 5 minutes and fluorescence was measured using a plate reader at excitation and emission wavelengths of 535 and 590 nm, respectively. OD_600_ was measured from the corresponding samples, and fluorescence was normalized as relative fluorescence units divided by OD_600_ (RFU/OD_600_).

For statistical analyses, the maximum RFU/OD_600_ values observed over the time course were used for treatment comparisons. Klebsiella pS85 cultures grown aerobically with 2% (v/v) glycerol were used to evaluate the correspondence between PHB abundance estimated with normalized fluorescence and the crotonic acid assay. Pearson correlation and ordinary least-squares linear regression were performed on paired time-point means from eight sampling times.

### Statistical analyses and modeling

All statistical analyses and graphics were performed in R using Rstudio (version 2026.10.0+233). Two-group comparisons of specific growth rates, maximum cell counts, nitrite and ammonium area under the concentration–time curves (AUCs), and maximum normalized Nile Red fluorescence were performed using two-sided Welch’s *t*-tests. To evaluate the effects of multiple experimental factors on PHB production, a full factorial linear model was fitted to PHB measurements (% cell dry weight, CDW) (*n* = 108). The model included bacterial species (*Enterobacter*, *Klebsiella*, and *Tolumonas*), plasmid (pC1k and pS85), lignin substrate (IL and LL), and growth condition (aerobic, nitrate-reducing, and fermentative), as well as all interactions among these four factors.

The linear model was fitted using the lm() function in R. Reference levels included *Enterobacter*, pC1k, LL, and aerobic growth. Model-adjusted pairwise comparisons were calculated using estimated marginal means with the emmeans package. Differences in PHB content were represented with percentage points of CDW with standard errors, 95% confidence intervals, and unadjusted two-sided *p*-values. Residual-versus-fitted, normal Q–Q, scale-location, and residual-versus-leverage plots were used to evaluate model assumptions. Shapiro–Wilk tests were also performed on model residuals to identify deviations from normality.

Genome-scale metabolic models were constructed using genome sequences of *E. lignolyticus* SCF1 (GCA_000164865), *K. oxytoca* BRL6-2 (GCA_000507385), and *T. lignolytica* BRL6-1 (GCA_000527035) obtained from NCBI Genbank. The genomes were reannotated using the Rapid Annotations using Subsystems Technology toolkit (RASTtk) (Brettin et al. 2015) and further refined using eggNOG-mapper (Cantalapiedra et al. 2021). The reannotated genomes were then imported into the U.S. Department of Entergy Systems Biology Knowledgebase (Kbase), where draft genome-scale models were generated using FBA_tools (Arkin et al. 2018; Henry et al. 2010). Following initial model construction, the models were exported from Kbase and imported into Google Colaboratory (Colab) for further manual curation, metabolic pathway reconstruction, and constraint-based modeling using COBRApy (Ebrahim et al. 2013).

## Results and Discussion

### All genetically engineered strains grew aerobically and anaerobically on IL-lignin and lignol lignin

All three engineered strains grew under aerobic, nitrate-reducing, and fermentative conditions with either IL hydrolysate (IL) or Lignol lignin (LL) (Figure 1). Specific growth rates were generally higher with IL hydrolysate than with LL, with an average IL/LL growth rate ratio of 1.24 +/- 0.31 across treatments (Supplementary Table S1). *Klebsiella* containing pC1k grew 1.75- and 1.29-fold faster with IL than with LL under aerobic (p=0.042) and nitrate-reducing (p=0.005) conditions, respectively. *Enterobacter* containing pC1k also grew 1.31-fold faster with IL than with LL under fermentative conditions (p=0.026).

**Figure 1.**
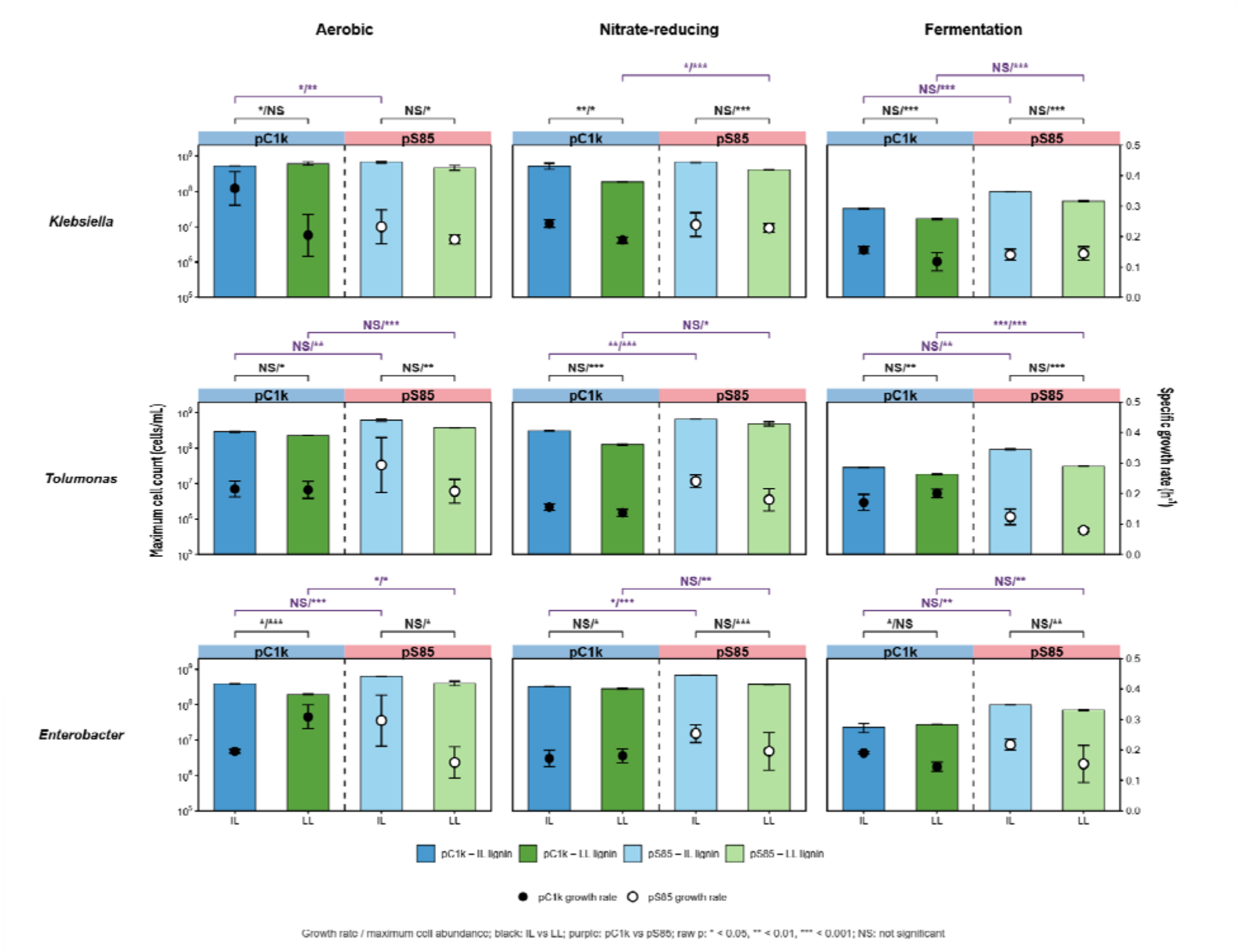
Growth of engineered bacterial strains on IL hydrolysate and LL lignin. Maximum cell counts (bars, left axis) and specific growth rates (circles, right axis) of *Klebsiella*, *Tolumonas*, and *Enterobacter* containing either pC1k or pS85 during aerobic, nitrate-reducing, or fermentative growth with IL hydrolysate (IL) or Lignol lignin (LL). Filled and open circles represent specific growth rates of pC1k- and pS85-containing strains, respectively. Cultures containing pS85 were supplemented with 0.1% (w/v) arabinose to induce expression of the *phaCAB* operon. Bars and circles represent means, and error bars indicate standard deviations from three biological replicates. Statistical significance for specific growth rates and maximum cell abundances is indicated separately, with values separated by a forward slash (growth rate/cell abundance). Statistical significance was determined using two-sided Welch’s t-tests (*p<0.05, **p<0.01, ***p<0.001; NS, not significant).

The higher growth rates observed when cells were grown with IL hydrolysate reflect differences between the two lignin preparations in the availability of soluble organic compounds. IL hydrolysate contains higher concentrations of soluble sugars and aromatic compounds that can be readily utilized by microorganisms (Brandt et al. 2013; Sundstrom et al. 2018). LL lignin, on the other hand, is the insoluble fraction of the pretreatment process and contains lower concentrations of these soluble compounds.

Although all three strains grew under fermentative conditions, maximum cell counts were dramatically lower than those observed under aerobic or nitrate-reducing conditions. Maximum cell abundances were 5.7-36.2-fold higher under aerobic conditions (p ≤ 0.01) and 5.3-16.1-fold higher under nitrate-reducing conditions (p ≤ 0.01) than under fermentative conditions. These differences likely reflect the energetic advantages associated with the availability of external electron acceptors.

Growth rates also varied between strains containing pC1k and pS85, although these differences cannot be attributed solely to the expression plasmid. Unlike pC1k, which constitutively expressed *phaCAB*, pS85 required supplementation with 0.1% (w/v) arabinose for induction. All three strains could use arabinose as a carbon source (Supplementary Figure S2), and this contributed to growth in pS85-containing cultures. Under nitrate-reducing conditions with IL, *Enterobacter* and *Tolumonas* containing pS85 grew 1.48- and 1.54-fold faster, respectively, than cultures containing pC1k (p=0.024 and p=0.008).

Differences in growth rates were also observed among species, although none of the three species consistently grew faster than the others under all conditions. Under aerobic conditions with IL, *Klebsiella* containing pC1k grew 1.83- and 1.67-fold faster than *Enterobacter* (p=0.034) and *Tolumonas* (p=0.029) containing pC1k, respectively. Under nitrate-reducing conditions with IL, *Klebsiella* containing pC1k also grew 1.41- and 1.56-fold faster than *Enterobacter* (p=0.028) and *Tolumonas* (p<0.001), respectively.

**Supplementary Figure S2.**
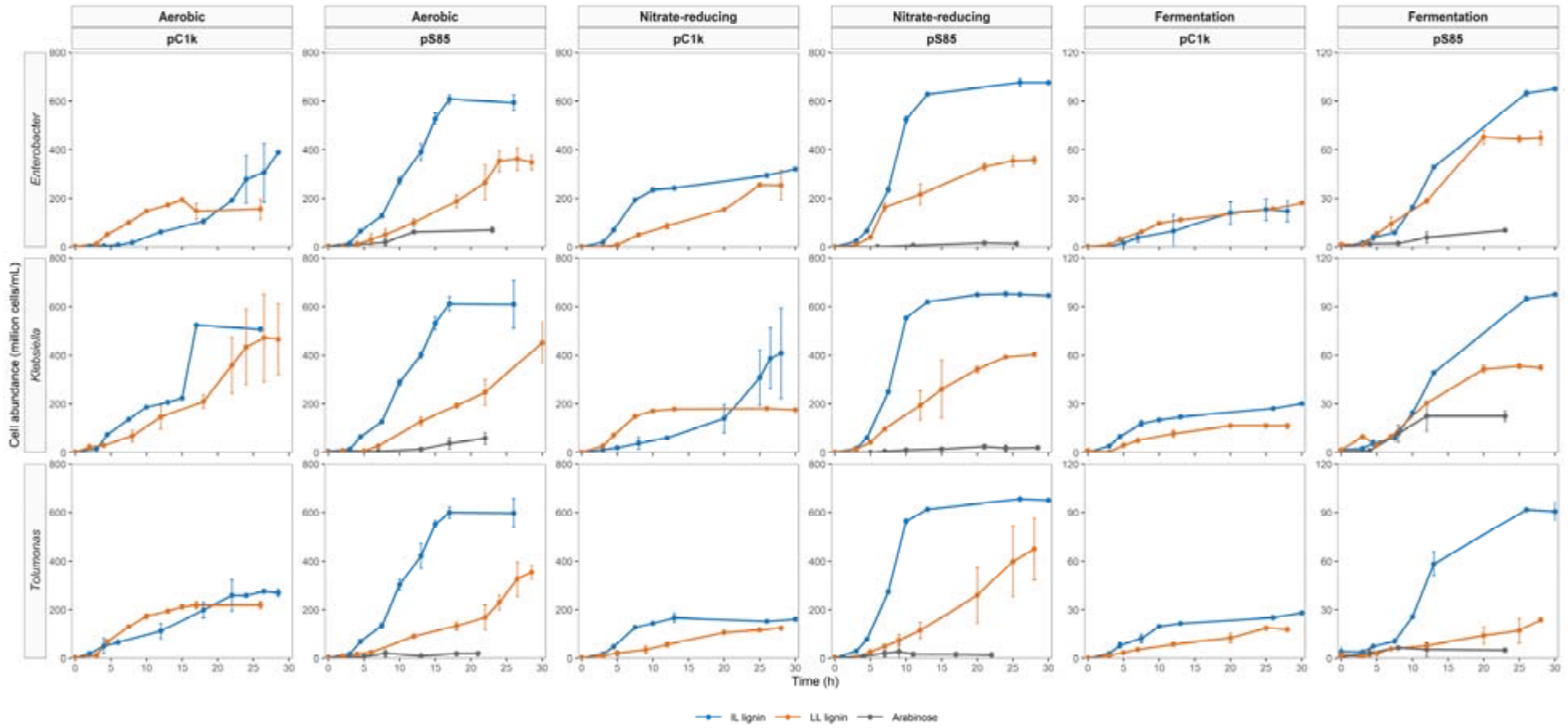
Growth of engineered bacterial strains on lignin substrates under aerobic, nitrate-reducing, fermentative conditions. Changes in cell abundance over time for *Enterobacter*, *Klebsiella*, and *Tolumonas* containing either pC1k or pS85 during aerobic, nitrate-reducing, or fermentative growth with IL hydrolysate (IL) or Lignol lignin (LL). Cell abundance was determined by direct microscopic counts of DAPI-stained cells and is expressed as millions of cells per milliliter. All pS85-containing cultures received 0.1% (w/v) arabinose to induce expression of the *phaCAB* operon. Controls included pS85-containing strains grown with arabinose in the absence of lignin. Points represent mean cell abundances and error bars indicate standard deviations from three biological replicates.

### Nitrite and ammonium production during nitrate-reducing growth

All three strains produced nitrite and ammonium during anaerobic growth with 15 mM nitrate and either IL hydrolysate or LL (Figure 2). *Enterobacter* and *Klebsiella* accumulated high concentrations of both nitrite (up to 11.3 and 7.5 mM, respectively) and ammonium (up to 5.8 mM in both species). Nitrite concentrations initially increased and then subsequenctly declined as ammonium concentrations increased. This pattern is consistent with dissimilatory nitrate reduction to ammonium (DNRA). Genomic analysis of *Enterobacter* and *Klebsiella* revealed the presence of genes involved in DNRA, including those encoding respiratory nitrate reductase (*narGHI*) and NADH-dependent nitrite reductase (*nirBD*) (Deangelis et al. 2011; Woo et al. 2014).

**Figure 2.**
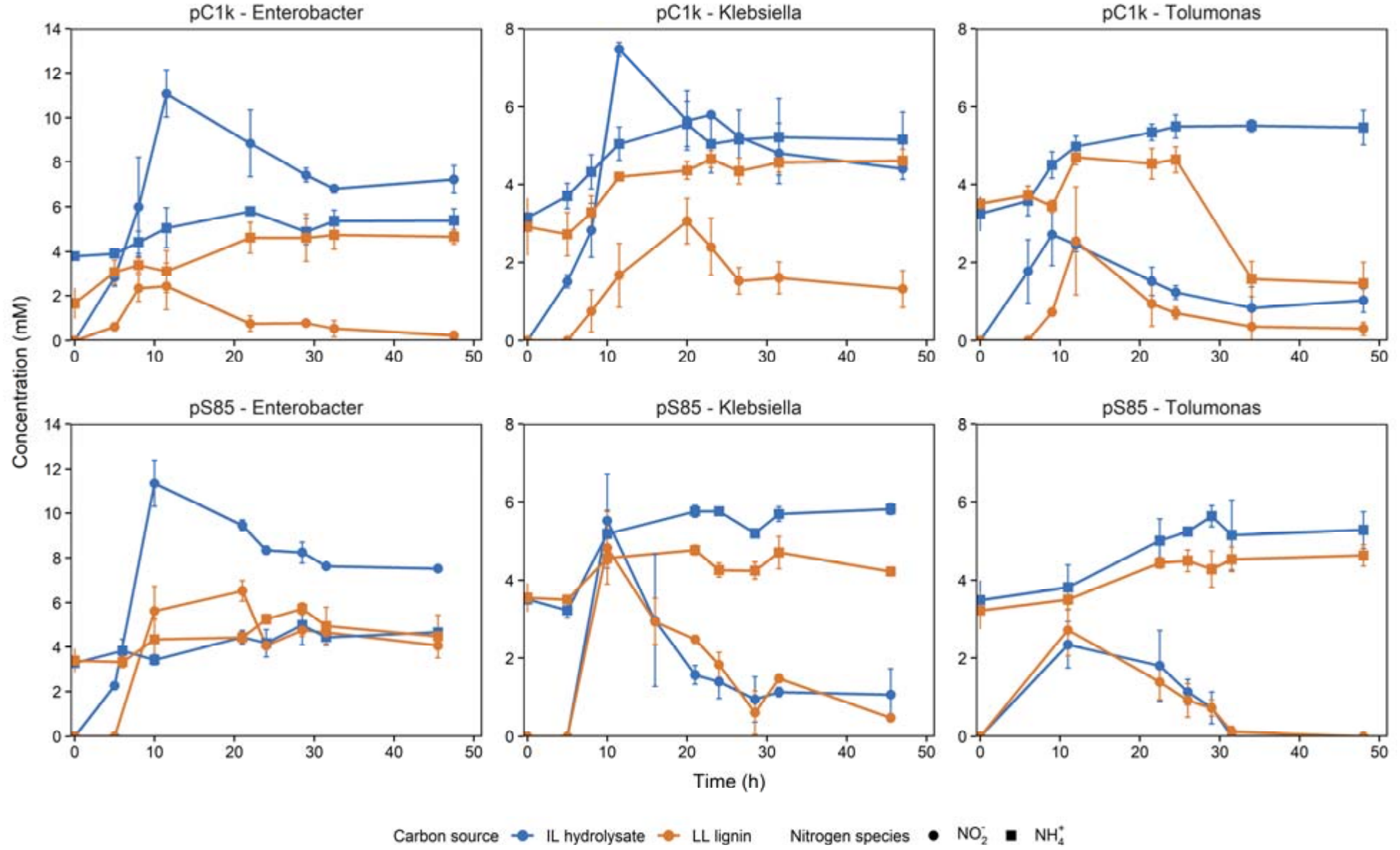
Nitrite and ammonium production during nitrate-reducing growth on lignin. Changes in nitrite (NO_2_^-^) and ammonium (NH_4_^+^) concentrations during growth of *Enterobacter*, *Klebsiella*, and *Tolumonas* containing either pC1k (top row) or pS85 (bottom row). Cultures were supplied with 15 mM nitrate and either IL hydrolysate or Lignol lignin (LL) as the lignin substrate. Blue and orange lines represent IL hydrolysate and LL lignin, respectively, while circles and triangles distinguish nitrite and ammonium. Cultures containing pS85 were supplemented with 0.1% (w/v) arabinose. Points represent means, and error bars indicate standard deviations from three biological replicates.

*Tolumonas* showed a slightly different pattern, accumulating lower concentrations of nitrite (2.7 mM) but comparable concentrations of ammonium (5.6 mM). Genomic analysis of *Tolumonas* revealed that it lacks genes encoding respiratory reductase NarGHI but contains genes encoding assimililatory nitrate reductase (*nasAB*) and nitrite reductase (*nirBD*) (Billings et al. 2015). *Tolumonas* containing pS85 grew 1.94- and 2.10-fold faster under nitrate reducing than under fermentative conditions with IL hydrolysate (p=0.013) and LL (p < 0.001), respectively. All *Tolumonas* cultures also reached substantially higher cell abundances in the presence of nitrate, with maximum cell counts 6.8- to 16.1-fold higher than those observed under fermentative conditions (p < 0.01). The production of nitrite and ammonium, together with the higher cell abundances observed in the presence of nitrate, suggests that although *Tolumonas* lacks the genes required for conventional respiratory nitrate reduction, it may utlize NasAB and NirBD to regenerate NAD^+^ from NADH, thereby enhancing ATP production through substrate-level phosphorylation during fermentation.

### PHB accumulation during growth with lignin-derived substrates

To confirm the presence of PHB, fluorescence microscopy was performed on Nile Red stained cells containing pS85 following aerobic growth with IL hydrolysate (Figure 3). Intracellular fluorescent granules were observed in all three engineered strains, consistent with PHB accumulation.

**Figure 3.**
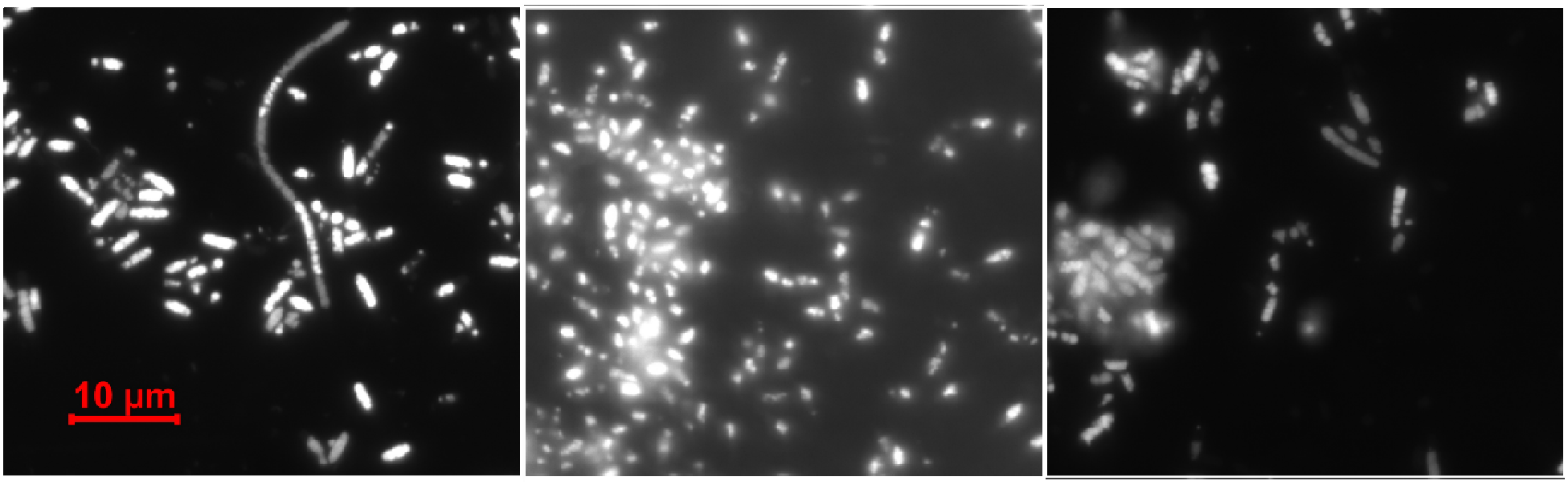
Visualization of PHB granules in engineered bacterial strains. Fluorescence micrographs of *Enterobacter*, *Klebsiella*, and *Tolumonas* containing pS85 following aerobic growth with IL lignin. Cells were stained with Nile Red to visualize intracellular PHB granules. Cultures were supplemented with 0.1% (w/v) arabinose to induce expression of the *phaCAB* operon. Scale bar, 10 µm.

After microscopy confirmed that PHB granules were being formed in the three strains, crotonic acid assays were used to quantify PHB accumulation. All three engineered strains accumulated PHB with both IL and LL, although PHB content varied with substrate, growth conditions, and expression system (Figure 4; Supplementary Table S3). PHB accumulation was highest during aerobic growth, followed by nitrate reducing growth, with the lowest PHB accumulation observed during fermentative growth. *Enterobacter* containing pS85 grown with LL accumulated 1.91-fold more PHB under aerobic than under nitrate reducing conditions (p=0.044), while *Tolumonas* containing pC1k grown with IL accumulated 2.91-fold more PHB under aerobic than under nitrate reducing conditions (p=0.0093). In several treatments, PHB accumulation under nitrate-reducing conditions was comparable to aerobic levels, particularly with pS85. For example, pS85-containing *Enterobacter, Tolumonas*, and Klebsiella accumulated only 1.10-, 1.04-, and 1.18-fold more PHB, respectively, during aerobic growth with IL than during nitrate-reducing growth (p=0.31, 0.59, and 0.37).

**Figure 4.**
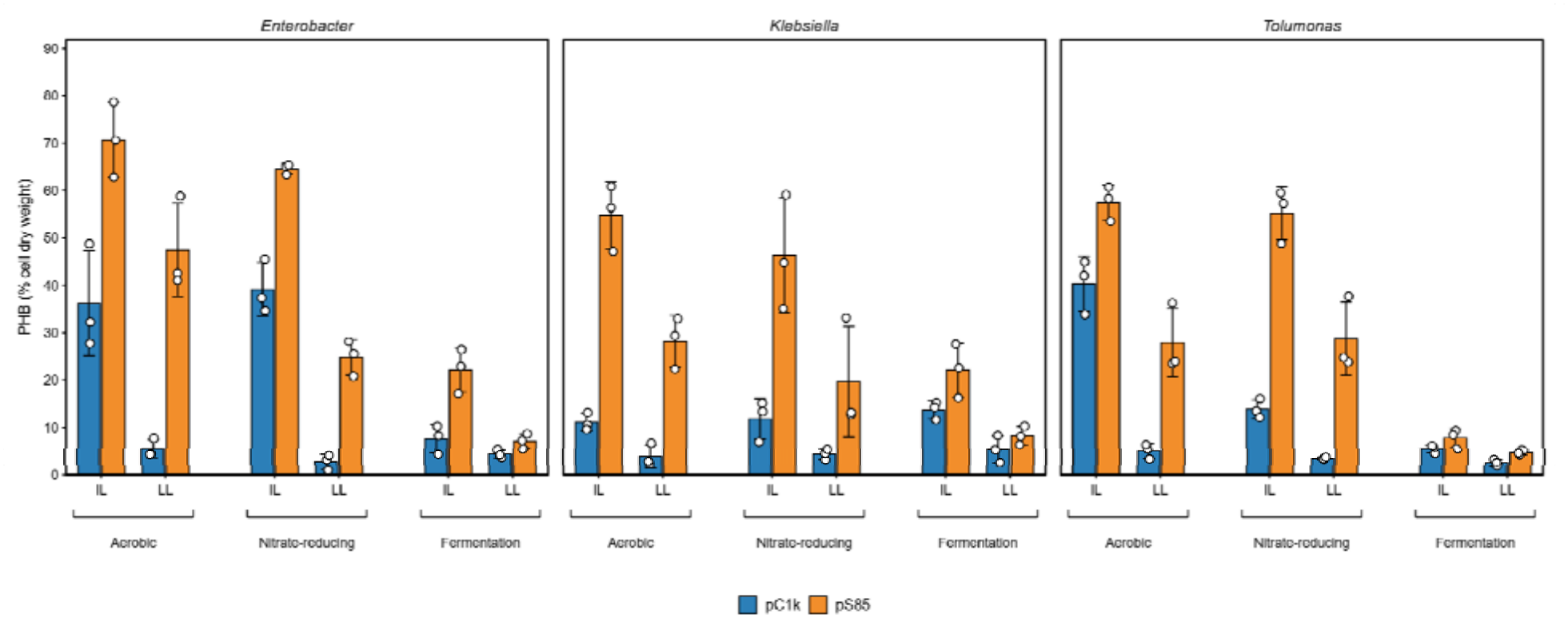
PHB accumulation during aerobic and nitrate-reducing growth on lignin. PHB content (% cell dry weight, CDW) in Enterobacter, Klebsiella, and Tolumonas containing either pC1k or pS85 following growth with IL hydrolysate (IL) or lignol lignin (LL) under aerobic, nitrate-reducing, and fermentative conditions. PHB content was determined using the crotonic acid assay. Blue and orange bars represent IL hydrolysate and LL lignin, respectively. Cultures containing pS85 were supplemented with 0.1% (w/v) arabinose. Bars represent mean PHB content, error bars indicate standard deviations, and open circles represent individual biological replicates.

Differences in PHB accumulation were apparent when nitrate-reducing and fermentative cultures were compared. With IL, *Enterobacter* containing pC1k and pS85 accumulated 5.15- and 2.92-fold more PHB under nitrate-reducing conditions than under fermentative conditions, respectively (p=0.0032 and 0.0028). *Tolumonas* containing pC1k and pS85 also accumulated 2.54- and 7.12-fold more PHB under nitrate-reducing conditions with IL (p=0.0095 and 0.0020). The tendency for PHB accumulation to be greatest during aerobic growth, followed by nitrate-reducing growth and then fermentation, likely reflects differences in energy conservation and the availability of reducing equivalents. Although PHB biosynthesis does not require oxygen, the acetoacetyl-CoA reductase (PhaB) from *C. necator* is NADPH-dependent, and differences in central metabolism can influence the availability of both acetyl-CoA and NADPH for PHB biosynthesis. During fermentation, most of the reducing power is in the form of NADH rather than NADPH. The availability of NADPH may therefore limit PHB biosynthesis under fermentative conditions. The importance of this cofactor was supported by studies that showed that replacing PhaB with NADH-dependent acetoacetyl-CoA reductase in engineered E. coli dramatically improved PHB production under fermentative conditions (Carlson et al. 2005).

Both aerobic and dissimatory nitrate respiration have an energetic advantage over fermentation because they both generate a proton motive force (PMF), which drives ATP synthesis and can also facilitate the production of NADPH from NADH by the membrane-bound transhydrogenase PntAB (Sauer et al. 2004). The genomes of all three species contain genes encoding PntAB, indicating that all three species have the potential to generate NADPH in this manner. During fermentation, ATP generation is dependent on substrate-level phosphorylation, and the capacity for NADPH generation through PMF dependent transhydrogenases is reduced. In the case of *Tolumonas*, which lacks a respiratory nitrate reductase and does not generate a PMF during nitrate reduction, nitrate and nitrite reduction may provide an energetic advantage by facilitating the regeneration of NAD^+^ during fermentative metabolism, allowing continued carbon oxidation and ATP generation through substrate-level phosphorylation.

Several studies have demonstrated PHB accumulation under nitrate reducing conditions. For example, *Paracoccus denitrificans* accumulated relatively low levels of PHB during nitrate reduction with acetate as the electron donor (∼5 mg PHB/g cellular protein, estimated to be <0.5% CDW) (Barak and van Rijn 2000). *Aromatoleum aromaticum* EbN1 accumulated PHB during growth on aromatic compounds, with PHB contents reaching ∼5% of cell dry weight with benzoate and 10.3% and 5.2% with ethylbenzene and toluene (Trautwein et al. 2012, 2008). *Azoarcus* sp. CIB also accumulated 13% of its CDW as PHB during nitrate dependent growth with toluene (Zamarro et al. 2017). PHB accumulation was also reported in *Pseudomonas stutzeri* P156, which accumulated up to 42% of its cell dry weight as PHB during anaerobic growth with lignosulfonate (Wang et al. 2013).

The PHB contents achieved by the engineered strains in this study under nitrate-reducing conditions exceeded those reported in these previous studies of anaerobic PHB production. For example, PHB accounted for 64.6%, 55.2%, and 46.3% of cell dry weight in *Enterobacter*, *Tolumonas*, and *Klebsiella* containing pS85, respectively, during nitrate-reducing growth with IL hydrolysate. These results highlight the potential of these engineered strains for PHB production from lignin-derived feedstocks under anaerobic conditions.

### PHB accumulation over time could be monitored using Nile red fluorescence

Previous studies have used Nile Red fluorescence to monitor PHA accumulation during cultivation (Elain et al. 2015; Kumar et al. 2017). However, changes in fluorescence over time can reflect both PHA accumulation and changes in cell density. To account for differences in biomass, the fluorescence can be normalized to optical density at 600 nm (OD_600_). Therefore, in this study, Nile red fluorescence (excitation and emission wavelengths of 535 and 590 nm, respectively) was normalized to OD_600_. These normalized fluorescence values were compared with PHB content determined using the crotonic acid assay, and a strong positive correlation was observed (Pearson r=0.914, R2=0.836, p=0.00147) (Figure 5A). These results demonstrate that OD_600_-normalized Nile Red fluorescence assays can be used as a rapid indicator of PHB accumulation during cultivation.

**Figure 5.**
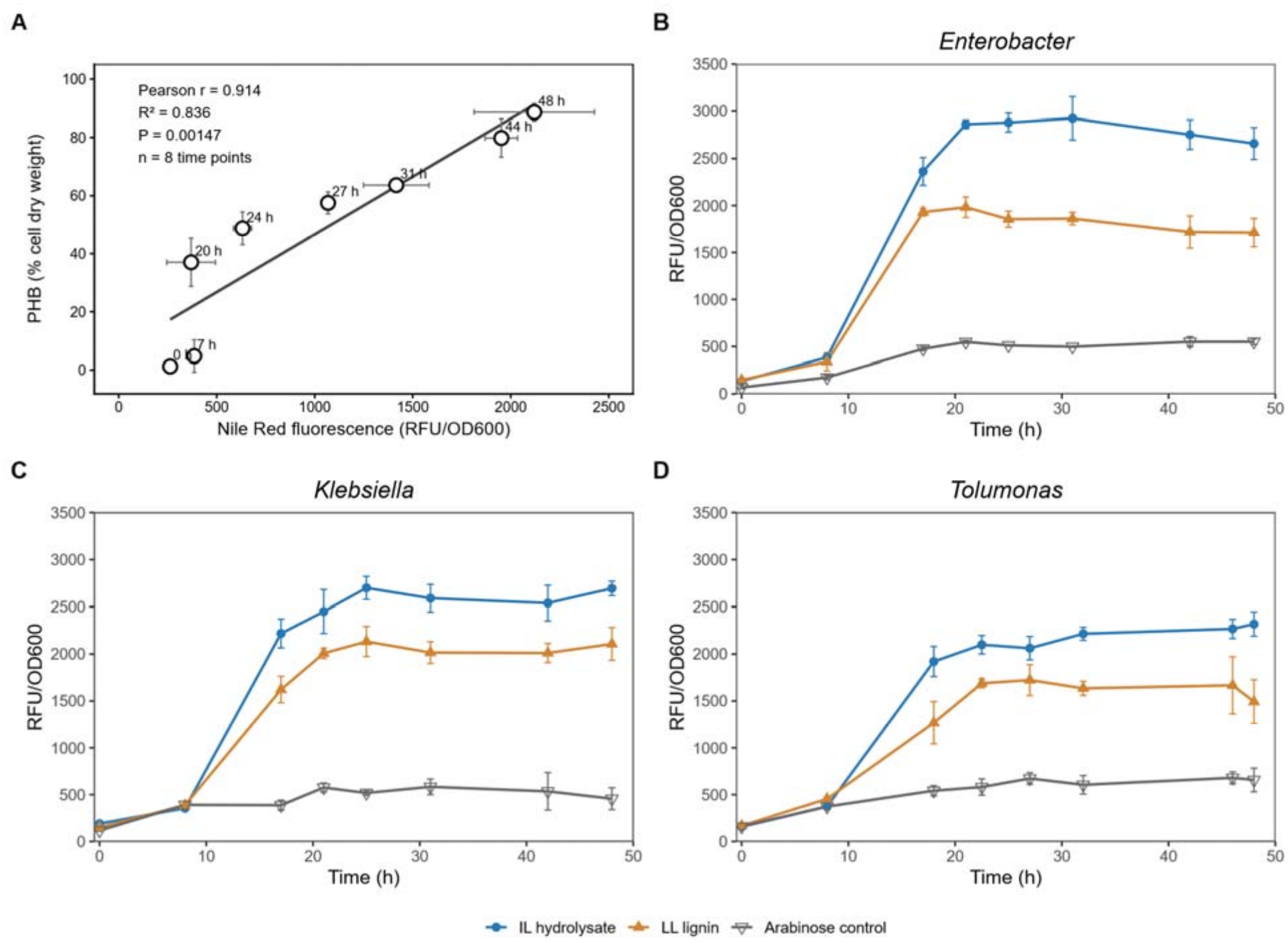
Correlation between Nile red fluorescence and PHB ontent and temporal patterns of PHB accumulation during nitrate-reducing growth. (A) Correlation between normalized Nile Red fluorescence (RFU/OD_600_) and PHB content (% cell dry weight) determined by the crotonic acid assay. Each point represents the mean of three biological replicates at the indicated sampling time. Horizontal and vertical error bars represent standard deviations for Nile red fluorescence and PHB content, respectively. The solid line represents the linear regression, and Pearson’s correlation coefficient (r), coefficient of determination (R^2^), and p-value are indicated. Temporal changes in normalized Nile red fluorescence in (B) *Enterobacter*, (C) *Klebsiella*, and (D) *Tolumonas* containing pS85 during nitrate-reducing growth with IL (blue circles), LL (orange circles), or arabinose alone (gray inverted triangles). Cultures were supplemented with 0.1% (w/v) arabinose to induce expression of the *phaCAB* operon. Values represent means +/- standard deviations of three biological replicates. Statistical comparisons of maximum normalized Nile red fluorescence between substrates and species are provided in Supplementary Table S4.

Monitoring normalized Nile Red fluorescence over time revealed substantial increases in flurorescence indicative of PHB accumulation during growth under nitrate reducing conditions in strains containing pS85 (Figure 5B-D). Consistent with the results of the crotonic acid assays; maximum Nile red fluorescence was significantly higher in cultures grown with IL than with LL in all three species (Supplementary Table S4). For example, maximum fluorescence was 1.49-, 1.23, and 1.29-fold higher with IL than with LL in *Enterobacter*, *Klebsiella*, and *Tolumonas*, respectively (p=0.0015, 0.0019, and 0.0046).

In all three species, normalized Nile red fluorescence increased rapidly during the first 20 to 30 hours of cultivation with IL or LL and remained elevated throughout the remainder of the cultivation period. In contrast, fluorescence remained low in cultures grown with arabinose alone, showing that lignin-derived substrates contributred to PHB accumulation in these cultures.

### Identification of optimal parameters for PHB production in strains

To evaluate the relative influence of plasmid type, growth condition, lignin preparation, and bacterial species on PHB accumulation, a full factorial linear model was fitted to the PHB content determined using the crotonic acid assay (Figure 6, Supplementary Table S5). The model accounted for 95.5% of the variation in PHB content (R^2^ = 0.955). Model-adjusted comparisons showed that all four factors influenced PHB accumulation. Cultures containing pS85 accumulated an estimated 21.2 percentage points more PHB (as a percentage of cell dry weight, CDW) than those containing pC1k (95% CI: 19.1-23.3; p < 0.001). Aerobic cultures accumulated 6.2 percentage points more PHB than nitrate-reducing cultures (95% CI: 3.1-9.2; p = 0.0004), and nitrate-reducing cultures accumulated 17 percentage points more PHB than fermentative cultures (95% CI: 14.5-19.4; p < 0.001). These results indicate that the availability of an external electron acceptor (oxygen or nitrate) had a significant impact on PHB accumulation, consistent with the results of the individual growth experiments.

**Figure 6.**
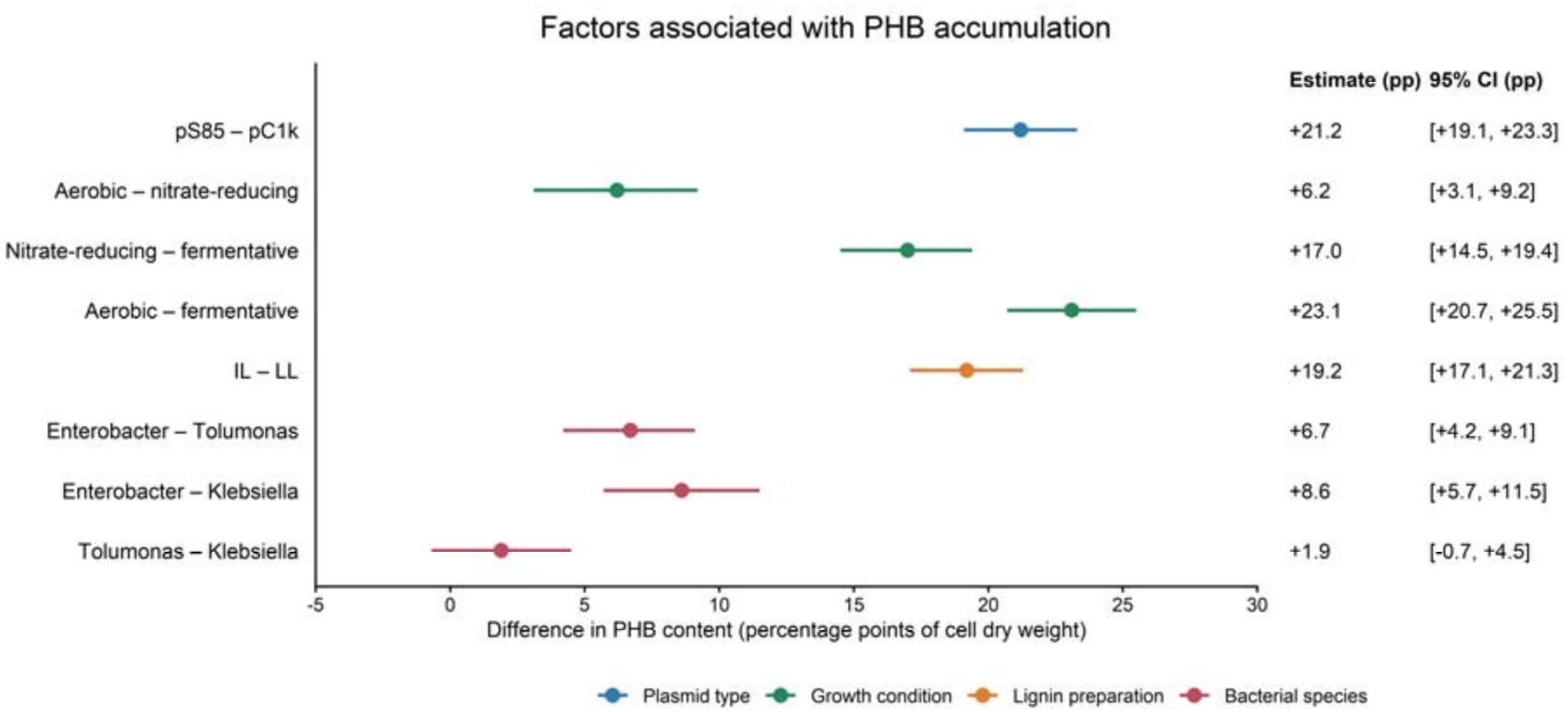
Model estimated effects of experimental factors on PHB accumulation. Estimated differences in PHB content (% cell dry weight, CDW) associated with plasmid type (pS85 vs pC1k), growth condition (aerobic versus nitrate reducing, nitrate reducing versus fermentative, and aerobic versus fermentative), lignin preparation (IL hydrolysate versus lignol lignin), and bacterial species (*Enterobacter* versus *Tolumonas*, *Enterobacter* versus *Klebsiella*, and *Tolumonas* versus *Klebsiella*). Estimates were obtained from a full factorial linear model fitted to PHB content determined using the crotonic acid assay. Model-adjusted differences were calculated by averaging equally over the other experimental factors. Points represent estimated differences in PHB content (percentage points of CDW), and horizontal bars indicate 95% confidence intervals calculated using the Welch-Satterthwaite approximation. Positive values indicate greater PHB accumulation in the first treatment or species listed. Colors distinguish the experimental factors.

Lignin preparation also had a substantial effect on PHB accumulation. Cultures grown with IL accumulated an estimated 19.2 percentage points more PHB than those grown with LL (95% CI: 17.1-21.3; p < 0.001). Differences in PHB accumulation between IL and LL were greatest in *Enterobacter*, followed by *Tolumonas* and *Klebsiella*, with estimated differences of 24.7, 18, and 15 percentage points, respectively (p < 0.001 for all three species). Differences among bacterial species were also apparent. *Enterobacter* accumulated an estimated 8.6 percentage points more PHB than *Klebsiella* (95% CI: 5.7-11.5; p < 0.001) and 6.7 percentage points more than *Tolumonas* (95% CI: 4.2-9.1; p<0.001). No significant difference in PHB accumulation was observed between *Tolumonas* and *Klebsiella* (p=0.138).

### Construction and Analysis of Genome-Scale Metabolic Models

Genes encoding laccases and dye-decolorizing (DyP) peroxidases were identified in the genomes of all three species (Supplementary Table S6). These enzymes can facilitate the oxidation of lignin polymers and oligomers present in the lignin substrates (Figure 7). Laccases require O_2_ for activity, whereas DypP utilize H_2_O_2_ and can therefore potentially facilitate lignin oxidation under anaerobic conditions when H□O□is provided exogenously. The genomes of the three strains also contained genes encoding esterases and carbohydrate-hydrolyzing enzymes, including endoglucanases, β-glucosidases, and β-xylosidases, which can catalyze the release of additional substrates from lignin-associated carbohydrates and ester-linked aromatic compounds. Genes encoding transporters that could enable the uptake of aromatic compounds including *p*-coumarate, ferulate, vanillin, vanillate, syringaldehyde, and syringate, as well as carbohydrates, including glucose, xylose, arabinose, and cellobiose, were also identified.

**Figure 7.**
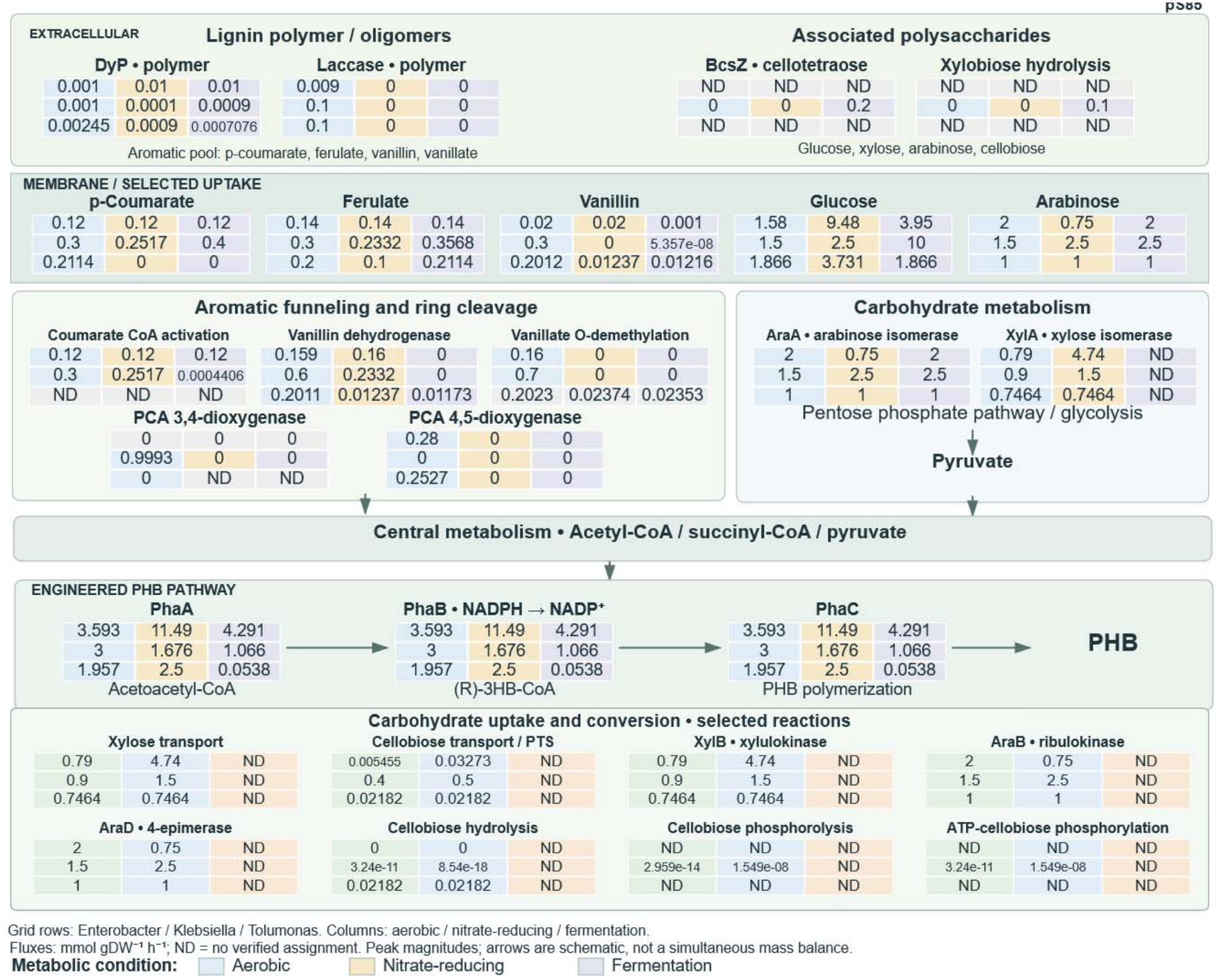
Comparative metabolic map of lignin-derived aromatic compound and carbohydrate metabolism coupled to PHB biosynthesis in pS85-containing SCF1, Klebsiella oxytoca BRL6-2, and Tolumonas lignilytica BRL6-1 under aerobic, nitrate-reducing, and fermentative conditions. Values represent peak modeled reaction flux magnitudes (mmol gDW⁻¹ h⁻¹). ND indicates that a verified reaction assignment was unavailable. Arrows indicate metabolic connectivity and do not represent a simultaneous flux balance. Further details regarding the models are provided in Supplementary Table S6 and Supplementary Figures S3 and S4.

Following transport into the cell, these strains have the genetic potential to metabolize many of these aromatic compounds through reactions catalyzed by aromatic acid CoA ligases, enoyl-CoA hydratases/aldolases, aldehyde dehydrogenases, O-demethylases, decarboxylases, monooxygenases, and ring-cleaving dioxygenases (Figure 7; Supplementary Figures S3 and S4). Pathways for CoA-dependent degradation of *p*-coumarate and ferulate were represented in the *Enterobacter* and *Klebsiella* models, whereas decarboxylation reactions were involved in hydroxycinnamate conversion in *Tolumonas*. Additionally, genes encoding enzymes involved in the conversion of vanillin to protocatechuate and syrinagaldehyde to gallate were found in the genomes of all three species. More extensive lignin aromatic degradatation was predicted under aerobic conditions because aromatic ring cleavage could occur through reactions catalyzed by protocatechuate 3,4-dioxygenase (PcaGH), protocatechuate 4,5-dioxygenase (LigAB), gallate 4,5-dioxygenase, and, in *Tolumonas*, catechol 2,3-dioxygenase. These pathways provide routes for aromatic carbon to enter central metabolism as acetyl-CoA, succinyl-CoA, pyruvate, and oxaloacetate.

In contrast, under nitrate-reducing and fermentative conditions, no flux was predicted through the oxygen-dependent aromatic ring-cleaving dioxygenases. However, flux was maintained through several upstream aromatic conversion reactions, including CoA ligases, hydratases/aldolases, aldehyde dehydrogenases, and decarboxylases. CoA-dependent conversion of *p*-coumarate and ferulate can release acetyl-CoA without requiring complete degradation of the aromatic ring. Carbohydrates present in the IL lignin substrate also provide a source of carbon for PHB production. Genes encoding enzymes involved in arabinose (AraA, AraB, and AraD) and xylose (XylA and XylB) metabolism enable these pentoses to enter the pentose phosphate pathway as D-xylulose-5-phosphate. Carbon from these substrates can then enter the nonoxidative pentose phosphate pathway and glycolysis to generate pyruvate, which can be converted to acetyl-CoA by pyruvate formate-lyase or pyruvate:ferredoxin oxidoreductase under anaerobic conditions. Once formed, acetyl-CoA can be converted to PHB by the heterologously expressed β-ketothiolase (PhaA), NADPH-dependent acetoacetyl-CoA reductase (PhaB), and PHB synthase (PhaC) from *Cupriavidus necator*.

Comparison of the metabolic models developed for the constitutive (pC1k) and arabinose-inducible (pS85) strains revealed relatively conserved flux patterns through extracellular lignin oxidation, carbohydrate hydrolysis, and several aromatic conversion pathways. Greater differences between the two plasmid types were observed in pentose metabolism, central carbon metabolism, respiratory activity, fermentation pathways, and engineered PHB biosynthesis (Supplementary Figures S3 and S4). The models were in good agreement with experimental measurements of maximum PHB content, with 14 of the 18 predictions (77.8%) falling within one standard deviation and 15 (83.3%) falling within two standard deviations of the experimental means (Figure 8A-C).

**Figure 8.**
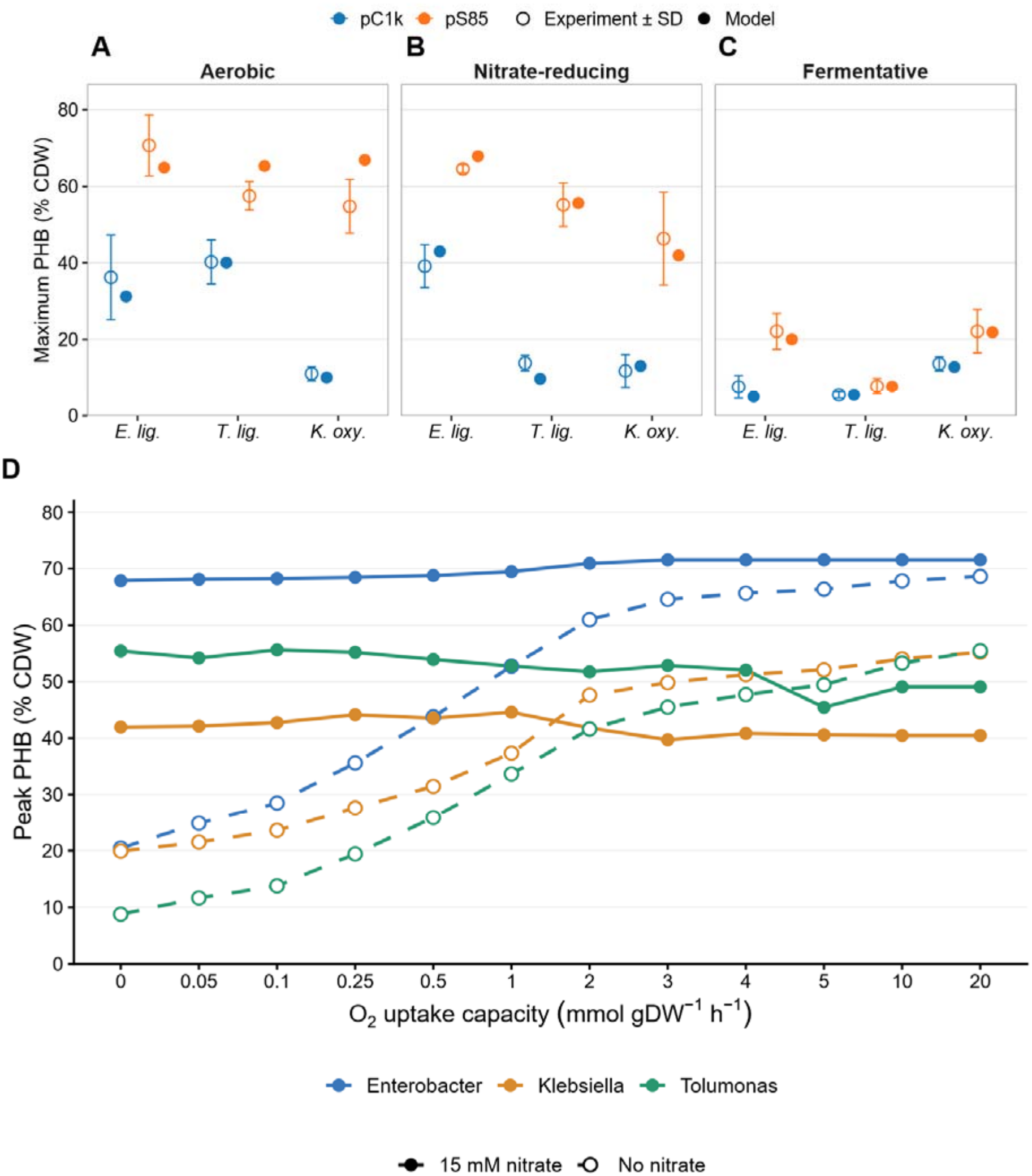
Comparison of experimentally determined and model-predicted PHB accumulation and the predicted effect of oxygen availability on PHB production. Maximum PHB content as a percentage of cell dry weight (CDW) in pC1k- and pS85-containing *Enterobacter* SCF1, *Klebsiella oxytoca* BRL6-2, and *Tolumonas lignilytica* BRL6-1 under (A) aerobic, (B) nitrate-reducing, and (C) fermentative conditions. Open symbols represent experimental means, error bars represent standard deviations, and filled symbols represent model predictions. (D) Predicted maximum PHB content in pS85-containing strains as a function of oxygen uptake capacity in the presence (solid lines, filled symbols) or absence (dashed lines, open symbols) of 15 mM nitrate. Oxygen uptake capacities are presented as discrete simulation treatments.

Consistent with experimental observations, modeled maximum PHB accumulation was lowest under fermentative conditions for all three species. Under fermentative conditions, a portion of the acetyl-CoA and reducing equivalents was directed toward the production of fermentation products through pathways involving phosphotransacetylase (Pta), acetate kinase (AckA), acetaldehyde and alcohol dehydrogenases (AdhE/AdhA), and lactate dehydrogenases (LdhA/LdhL). Competition between these pathways and PHB biosynthesis for carbon and reducing equivalents may contribute to the lower PHB accumulation observed under fermentative conditions. An additional difference among the species was the presence of a native NADH-dependent 3-hydroxybutyryl-CoA dehydrogenase in *Klebsiella*. Flux through this pathway, in addition to the *C. necator* pathway, was predicted under both aerobic and fermentative conditions in the pS85-containing strain.

To test the impact of oxygen on PHB accumulation, oxygen uptake capacity was varied from 0 to 20 mmol gDW⁻¹ h⁻¹ in models of pS85-containing strains in the presence and absence of nitrate (Figure 8D). When 15 mM nitrate was present in the medium, increasing oxygen uptake capacity had little effect on maximum PHB accumulation. In contrast, increasing oxygen uptake capacity significantly enhanced predicted PHB accumulation in the absence of nitrate. For example, when oxygen uptake capacity was increased from 0 to 3 mmol gDW⁻¹ h⁻¹, maximum PHB content increased 3.16-, 2.50-, and 5.19-fold in *Enterobacter*, *Klebsiella*, and *Tolumonas*, respectively. Further increases in oxygen uptake capacity resulted in more modest increases in PHB accumulation, suggesting that most of the beneficial effect of oxygen on PHB production occurred at relatively low oxygen uptake capacities.

These predictions suggest that the availability of an external electron acceptor can have a substantial influence on PHB accumulation. The establishment of a proton motive force through respiratory metabolism may facilitate NADPH generation by the membrane-bound proton-translocating transhydrogenase (PntAB), thereby increasing the availability of reducing equivalents for the heterologously expressed NADPH-dependent PhaB. Respiratory metabolism may also improve energy conservation and alter the distribution of carbon between PHB biosynthesis and fermentation products.

### Implications

The results of this study demonstrate that facultatively anaerobic bacteria can be genetically engineered to produce substantial amounts of PHB from lignin-containing waste streams under anaerobic conditions. Although growth and PHB accumulation were generally greatest under aerobic conditions, PHB contents comparable to those obtained during aerobic growth were observed under nitrate-reducing conditions, particularly in strains containing pS85. The greater PHB accumulation observed with IL hydrolysate than with LL suggests that pretreatment methods that increase the solubility of lignin-assocaited compounds can improve the availability of carbon for growth and PHB production.

The metabolic models indicated that electron acceptor availability and competition for carbon and reducing equivalents among metabolic pathways influence PHB production. Although aromatic ring cleavage was limited in the absence of oxygen, the models suggest that some lignin-derived aromatic compounds can be partially degraded to provide carbon for PHB biosynthesis. Carbohydrates associated with the lignin preparations also contributed to PHB production. Further genetic modifications that increase the availability of acetyl-CoA and reducing equivalents for PHB biosynthesis and improve the utilization of lignin-derived aromatic compounds could increase PHB yields in these strains. The ability to produce substantial amounts of PHB under nitrate-reducing conditions could reduce the costs associated with aeration and provide a means of converting lignin-rich waste streams generated during lignocellulosic biofuel production into commercially available bioplastics.

