## Supplementary Figure S4 for "High Polyhyroxybutyrate Accumulation from Lignin-Containing Substrates by Engineered Bacteria Under Nitrate-Reducing Conditions"

### pC1k | Comparative lignin-to-PHB metabolism

Rows: E = Enterobacter SCF1 T = Tolumonas BRL6-1 K = Klebsiella BRL6-2

**Aerobic** **Nitrate reducing** **Fermentation**

Peak magnitudes (mmol $gDW^{-1}$ $h^{-1}$); ND = unsupported or no matching historical flux

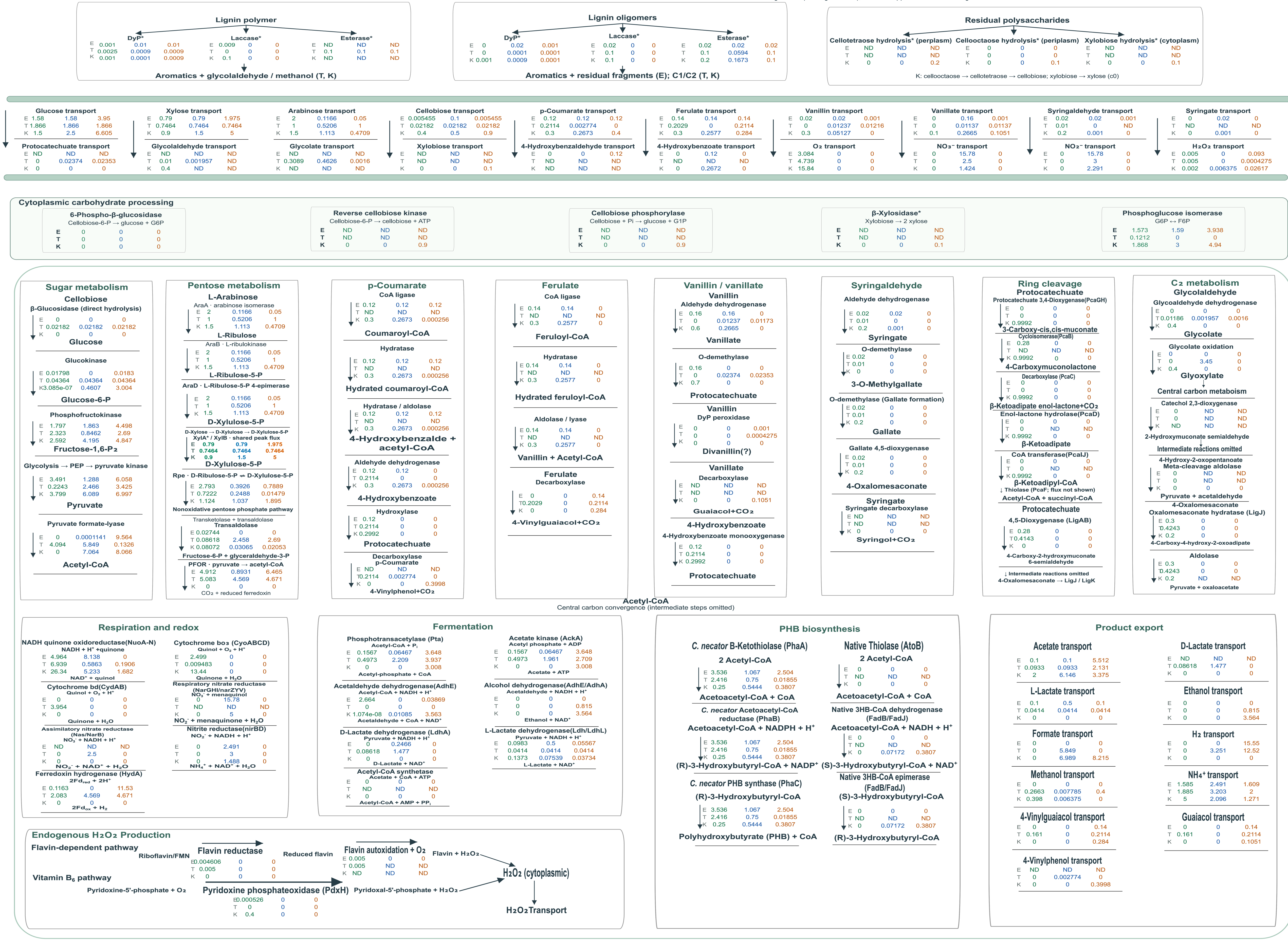
